# Sex shapes lifespan and systemic metabolism in the PS19 mouse model of tauopathy

**DOI:** 10.64898/2026.12.22.776134

**Authors:** Alexander Tate Lasher, Kaimao Liu, Parth Sarker, Liping Wang, Scott A. Summers, Liou Y. Sun

## Abstract

PS19 transgenic mice express human tau carrying the P301S mutation associated with early-onset familial frontotemporal dementia and are a well-studied model of tauopathy. However, existing literature remains heavily male-biased and restricted to central nervous system pathology. Whether biological sex acts as a primary regulator rather than a passive modifier of survival and metabolic homeostasis in tauopathy is poorly studied. Here, we evaluated natural lifespan, whole-body energy metabolism, hepatic glucose production, and tissue-specific lipidomes in male and female PS19 transgenic (Tg) mice. While tauopathy reduced overall survival, Tg mice exhibited pronounced sexual dimorphism, with males having a significantly shorter median lifespan than females (317 vs. 397 days). This male-accelerated decline coincided with rapid body mass loss and severe disruptions in glucose homeostasis. Older male Tg mice exhibited marked fasting hypoglycemia, blunted glucagon responsiveness, and downregulated expression of key hepatic glucose production genes (*G6pc*, *Pcx*, *Pygl*), abnormalities that were markedly attenuated in females. Indirect calorimetry showed reduced total energy expenditure across both sexes. Targeted lipidomics further unveiled sex- and tissue-dependent heterogeneity: male Tg mice displayed widespread lipid reductions in serum (47 species) and cerebellum (41 species), whereas female Tg mice exhibited alterations localized primarily to the cerebral cortex. No differences were detected in the lipidome of whole-brain homogenates, which may indicate that region-specific changes are masked when whole-brain homogenates are used and underscores the necessity of spatial resolution. Together, these findings establish biological sex as a critical regulator of survival, metabolic resilience, and lipid homeostasis in tauopathy, and demonstrate that peripheral dysfunction contributes significantly to disease severity.

## Introduction

The greatest risk factor for Alzheimer’s disease (AD) and many other neurodegenerative diseases is aging (Hou et al., 2019). The prevalence of these disorders will continue to rise as the aged population of developed nations continues to grow, posing a unique public health challenge (Callaway et al., 2025; Oeppen & Vaupel, 2002; Partridge et al., 2018). Tauopathies represent a large group of neurodegenerative disorders, such as AD, Pick’s disease, or frontotemporal dementia (FTD), characterized by the pathological aggregation of microtubule-associated protein tau (Boyko & Surewicz, 2022; Jack et al., 2018). A complete understanding of how the aging process influences the development of tauopathies is necessary to combat the public health challenge these disorders will bring to an aging population.

Biological sex is one of the most relevant factors in determining lifespan as well as the response to lifespan-extending interventions. Extensive evidence in humans demonstrates that females outlive males across a range of environmental conditions, and numerous laboratory studies have demonstrated sex differences in the response of rodents to lifespan-extending interventions (Austad & Bartke, 2015; Austad & Fischer, 2016). These sex differences reflect interacting genetic, hormonal, reproductive, and metabolic effects on the aging process. Perhaps because of sex’s effect on the aging process, sex may interact with the pathological processes in age-associated neurodegenerative disorders. In the case of AD, sex dramatically influences disease incidence and progression, with females exhibiting a higher frequency of AD diagnoses and faster rates of cognitive decline following diagnosis (Aggarwal & Mielke, 2023; Ferretti et al., 2018; Podcasy & Epperson, 2016). In several other tauopathies, females generally have less severe symptoms (Bayram et al., 2026). Although these studies implicate sex as a modifier of tau-associated disease, the extent to which sex alters survival and whole-organism physiology during tauopathy remains poorly understood.

Although pathological changes in the nervous system characterize AD and other tauopathies, their biological manifestations extend beyond the brain. Obesity and type 2 diabetes are significant risk factors for the development of AD and related dementias (Biessels et al., 2006; Nianogo et al., 2022). Consistent with this, mouse models of obesity display accelerated development of tau pathology, whereas transgenic tau or AD mouse models display impaired glucose homeostasis with defective adaptations to high-fat diets (Benderradji et al., 2022; Ito et al., 2024; Mody et al., 2011; Platt et al., 2016). Lipid metabolism, particularly with respect to sphingolipids, is also disrupted in AD and related tauopathies (Tong et al., 2024; Wei et al., 2023) and may provide a link between pathology in the brain and peripheral metabolic disruption as previous research has implicated sphingolipids in aging and metabolic disease (Huang et al., 2012; Meikle & Summers, 2017; Swinnen et al., 2014). Clinical studies have also identified rapid weight loss as a feature of AD and associated low body weight with poor survival in patients with AD and related dementias (Faxén-Irving et al., 2005; McKhann et al., 1984). Preclinical models also recapture this, demonstrating that the pathological effects of tau are not restricted to the brain (Joly-Amado et al., 2016).

The PS19 transgenic mouse model expresses P301S mutant human tau, a pathogenic variant of microtubule-associated protein tau linked to early-onset FTD, and develops insoluble tau aggregates in the brain with age (Yoshiyama et al., 2007). These qualities position the well-established PS19 mouse as a valuable tool to understand how the aging process interacts with the progression of tauopathies. Previous research suggests that AD pathology develops years before the onset of dementia symptoms are observed (Price & Morris, 1999). This indicates that the aging process, and by extension sex, are important components to consider in understanding AD and related tauopathies. The current body of preclinical research is dominated by male-biased studies, leaving sex-specific effects understudied in the context of tauopathies. In the present work, we directly address this gap by rigorously evaluating the natural lifespan, whole-body metabolism, and the lipidome of male and female PS19 transgenic mice.

## Methods

### Mice

Male and female B6C3F1/J PS19 mice, hemizygous for the P301S mutant tau transgene (Yoshiyama et al., 2007), were obtained from the Jackson Laboratory (stock #008169) and mated with wild-type C57BL/6J mice. The progeny were weaned and genotyped at 3 weeks of age. Genotyping was performed by PCR using DNA extracted from tail biopsies following a previously published protocol (Truett et al., 2000) and the following primers: Wild type Reverse 5’-TTCTTGGAACACAAACCATTTC -3’, Mutant Reverse 5’-AAATTCCTCAGCAACTGTGGT -3’, Common 5’-TTGAAGTTGGGTTATCAATTTGG -3’. Mice were group-housed, with a maximum of seven individuals per cage, in a facility maintained on a 12-hour light/12-hour dark cycle at 20–23°C. All animals had *ad libitum* access to standard NIH 31 rodent chow and drinking water except where mice were fasted, as indicated in the results section. All experimental protocols utilizing live animals were approved by the University of Alabama at Birmingham Institutional Animal Care and Use Committee.

### Survival Analysis

Animal health was inspected daily, at which point deaths were recorded. Mice that were moribund in appearance and unlikely to survive until the next health check, as determined by University of Alabama at Birmingham veterinary care staff unaffiliated with our laboratory and blinded to our experimental design, were euthanized within 24 h of this observation and the date of euthanasia was considered the death of the animal. Only natural deaths or mice euthanized for a moribund appearance were included in this lifespan analysis. Overall survival was compared between groups using the log-rank test and Cox proportional hazards models. Maximal lifespan, defined as the proportion of animals surviving at the 75^th^ and/or 90^th^ percentiles of lifespan, was evaluated using the quantile regression method detailed by Wang and colleagues (2004).

### Body Composition Analysis

The body weights of the colony were recorded longitudinally. At the ages indicated, mouse body composition was analyzed using quantitative magnetic resonance by the University of Alabama at Birmingham Small Animal Phenotyping Core as previously published (Icyuz et al., 2020).

### Glucose, Insulin, and Glucagon Tolerance Testing

Mice were fasted overnight (approximately 18 hours) prior to glucose or glucagon tolerance testing. Mice were not fasted prior to insulin tolerance testing, but food was removed immediately before the test began. Tail prick blood glucose was measured immediately prior to glucose/insulin/glucagon administration (“baseline” or “minute 0”) and at the time points indicated following an intraperitoneal challenge of 2g/kg of glucose, 1.5 unit/kg insulin (Humulin-R, Eli-Lilly) for younger animals, or 1 unit/kg insulin (Humulin-R, Eli-Lilly) for older animals, or 100µg/kg glucagon (Sigma-Aldrich). Blood glucose measurements were taken using an AgaMatrix PRESTO handheld blood glucometer.

### Real-time quantitative PCR

A cohort of 7-9-month-old mice was fasted for 6 hours then sacrificed by CO_2_ induced deep anesthesia and cervical dislocation. Livers were dissected; one lobe was processed for histology (detailed below), and the remaining liver tissue was frozen on dry ice. RNA was extracted from the frozen liver tissues using the RNeasy Lipid Tissue Mini Kit (Qiagen, Hilden, Germany) according to the manufacturer’s protocol. 1µg total RNA was reverse transcribed in a 20µL reaction containing 50U M-MuLV reverse transcriptase (New England Biolabs catalog# M0253), 1x reverse transcription buffer, 6µM random hexamers, 0.5µM dNTPs, and 8U of murine RNase inhibitor (New England Biolabs catalog# M0314). Reverse transcription reactions were incubated for 5 minutes at 25 degrees C, 60 minutes at 42 degrees C, and 20 minutes at 65 degrees C. qPCR reactions were carried out using the product of these reactions as template with Luna qPCR master mix (New England Biolabs catalog# M3003) on a Quantstudio 3 system using the following primers (sequences in the 5’ – 3’ direction):

*Rps18* F: TTCTGGCCAACGGTCTAGACAAC

*Rps18* R: CCAGTGGTCTTGGTGTGCTGA

*G6pc* F: CTGTTTGGACAACGCCCGTA

*G6pc* R: ATGACGTTCAAACACCGGAA

*Pcx* F: CTGAAGTTCCAAACAGTTCGAGG

*Pcx* R: CGCACGAAACACTCGGATG

*Pygl* F: GGCAGAAGTGGTGAACAATGACC

*Pygl* R: TCCGATAGGTCTGTGGCTGGAA

*Gck* F: CTGTTAGCAGGATGGCAGCTT

*Gck* R: TTTCCTGGAGAGATGCTGTGG

*Pck1* F: ATCATCTTTGGTGGCCGTAG

*Pck1* R: ATCTTGCCCTTGTGTTCT

*Gcgr* F: GTACGGCATCATAGCCAACT

*Gcgr* R: CCAGCACTGAACATTCTCAAAC

*Acacb* F: ACCAGCTTTATCCTGGGCTC

*Acacb* R: GACGGTGAAATCTCTGTGCAG

*Cpt2* F: CAGCACAGCATCGTACCCA

*Cpt2* R: TCCCAATGCCGTTCTCAAAAT

*Ppara* F: CGGTGTGTATGAAGCCATCT

*Ppara* R: TAAGGAACTCGCGTGTGATAAA

Fold change was calculated using the using the 2^−ddCt^ calculation with *Rps18* as an endogenous control.

### Western Blot

Frozen liver tissues from the 6-hour fasted mice were homogenized in ice cold RIPA buffer (50 mM Tris–HCl pH 8.0, 1 mM EDTA, 1% Triton X-100, 0.1% SDS, 150 mM NaCl) supplemented with protease and phosphatase inhibitor cocktail (Cell Signaling Technology, Danvers, MA catalog #5872) at a ratio of 1mL RIPA buffer per 100µg tissue. Homogenates were incubated on ice with agitation for 30 min, sonicated, and centrifuged for 10 min at 12,000 × g at 4°C. The supernatant was collected, and protein concentration was determined using the DC assay (Bio-Rad, Hercules, CA catalog #5000112). 40µg of total protein were added into Laemmli loading buffer (Bio-Rad, Hercules, CA catalog #1610747) supplemented with 2-mercaptoethanol, heated for 10 min at 95°C, and separated by SDS-PAGE. Proteins were electro-transferred to nitrocellulose membranes then blocked for 60 min with 5% bovine serum albumin in tris-buffered saline (20 mM Tris pH 7.6, 150 mM NaCl) with 0.1% Tween-20 (TBST). Membranes were probed with primary antibodies diluted in blocking buffer against the target, washed in TBST, probed with HRP-conjugated secondary antibodies raised against the host species of the primary antibody, washed again in TBST, then imaged using SuperSignal West Pico PLUS Chemiluminescent Substrate (Thermo Fisher catalog #34580) on a PXi imager (Syngene, Cambridge, UK). Band intensities of phosphorylated proteins were normalized to band intensities of native (non-phosphorylated) proteins and quantified using NIH ImageJ software. The following antibodies were used at the dilutions recommended by the manufacturer:

Rabbit anti-Phospho-Akt (Ser473) (Cell Signaling Technology, Danvers, MA, catalog #4060)

Rabbit anti-Phospho-Akt (Thr308) (Cell Signaling Technology, Danvers, MA, catalog #13038)

Rabbit anti-Akt (pan) (Cell Signaling Technology, Danvers, MA, catalog #4691)

Mouse anti-β-Actin (Sigma-Aldrich, Burlington, MA catalog #A2228)

Rabbit anti-Phospho-S6 (Ser235/236) (Cell Signaling Technology, Danvers, MA, catalog #2211)

Rabbit anti-S6 (Cell Signaling Technology, Danvers, MA, catalog #2217)

Rabbit anti-Phospho-CREB (Ser133) (Cell Signaling Technology, Danvers, MA, catalog #9198)

Rabbit anti-CREB (Cell Signaling Technology, Danvers, MA, catalog #9197)

HRP-conjugated Anti-rabbit IgG (Cell Signaling Technology, Danvers, MA, catalog #7074)

HRP-conjugated Anti-mouse IgG (Cell Signaling Technology, Danvers, MA, catalog #7076)

### Histology

The liver lobes from above were immediately immersed in 10% neutral buffered formalin overnight, dehydrated using a gradient of increasing ethanol concentration followed by safe clear (Fisherbrand catalog #11-002-220), infiltrated with paraffin, then embedded in paraffin. 10µm thick sections were mounted onto microscope slides, dehydrated in safe clear followed by a gradient of decreasing ethanol concentration, and stained using hematoxylin and eosin. Slides were imaged using a Leica DMI8 inverted microscope with a motorized stage.

### Indirect Calorimetry

The whole-body metabolism of our mice was assessed by indirect calorimetry using the Comprehensive Lab Animal Monitoring System (Oxymax CLAMS; Columbus Instruments Co., Columbus, OH). Mice were individually housed in calorimetry chambers with *ad-libitum* access to standard rodent chow and drinking water for a period of 48 hours, the first 24 hours of which were considered an acclimation period where gas exchange data was not analyzed. Oxygen consumption (VO_2_) and carbon dioxide production (VCO_2_) data were recorded every 9 minutes continuously, and these gas exchange values were averaged for each hour. Respiratory exchange ratio (RER) and energy expenditure were calculated as previously published (Icyuz et al., 2020; Icyuz et al., 2021). Glucose oxidation rate was calculated as 4.57*VCO_2_ – 3.23*VO_2_ and fat oxidation rate was calculated as 1.69*VO_2_ – 1.69*VCO_2_ (Franczyk et al., 2021; Simonson & DeFronzo, 1990). Where mean energy expenditure, glucose oxidation rates, or fat oxidation rates were compared, bodyweight was considered a covariate to appropriately account for the effect that bodyweight has on these indirect calorimetry values (Banks et al., 2025).

### Lipidomic Analysis

Serum and whole brains were collected from 7-9-month-old mice. Cortex and cerebellum were collected from a separate cohort of 9-14-month-old mice. Serum was collected from mice via cardiac puncture following CO_2_ induced deep anesthesia and cervical dislocation. Whole blood was allowed to clot at room temperature for 15 minutes and serum was collected by 3,000 x *g* centrifugation at 4°C for 10 minutes. Whole brains, cortex, and cerebellum were dissected from mice then frozen on dry ice. Whole brains were pulverized under liquid nitrogen using a mortar and pestle, and approximately 70–190 mg of tissue was processed for lipid extraction. Cortex and cerebellum were processed whole. Lipid extractions were conducted as we previously described (Poss et al., 2022) and the mass spectrometry methods have been detailed (Chaurasia et al., 2019; Poss et al., 2022). Briefly, extracts were resolved on an Acquity CSH C18 1.7 μm 2.1 × 50 mm column with a 1.7 μM VanGuard Pre-Column (Waters Corporation) maintained at 60°C and connected to an Agilent HiP 1290 Sampler and an Agilent 1290 Infinity Pump, equipped with an Agilent 1290 Flex Cube and an Agilent 6490 triple quadrupole (QqQ) mass spectrometer. Sphingolipids were detected using dynamic multiple reaction monitoring (dMRM) in positive ion mode. The source gas temperature was set to 210°C, with a gas (N_2_) flow of 11 L/min and a nebulizer pressure of 30 psi. The sheath gas temperature was 400°C, the sheath gas (N_2_) flow was 12 L/min, the capillary voltage was 4000 V, and the nozzle voltage was 500 V. The injection volume was 3 μL, and the samples were analyzed in a randomized order, with a pooled quality control sample injected 8 times throughout the sample queue. Lipids were quantified either against internal standards or, where standards were unavailable, based on HR-LC/MS, quasi-molecular ions and characteristic product ions as previously reported (Chaurasia et al., 2019; Poss et al., 2022). Lipid data was batch corrected using the Locally Weighted Scatter-plot Smoother (LOESS) algorithm (Rusilowicz et al., 2016). Lipid abundances (in pmol) were normalized to mg of tissue protein (where solid tissue was analyzed) or to ml of serum.

### Statistical Analysis

Lifespans were visualized using Kaplan-Meier curves. Overall survival was analyzed using a logrank test and cox proportional hazard modeling. Kaplan-Meier curves, logrank tests and cox proportional hazard models were generated using the survival and survminer packages in R (R Core Team, 2025). Maximal survival was assessed using a previously described quantile regression approach (Wang et al., 2004). Longitudinal measures of bodyweight, blood glucose, or indirect calorimetry values were compared using linear mixed models with type 3 sum-of-squares using the lme4 and lmerTest packages in R. Body composition, mean RER, and areas under the curve were compared by a two-tailed Welch’s t-test or a Mann-Whitney U-test (where data were non-normally distributed; assessed by a Shapiro-Wilk test) using the Rstatix package in R. Mean fat oxidation, glucose oxidation, and energy expenditure calculated during indirect calorimetry were analyzed with bodyweight as a covariate by ANCOVA using the Rstatix package in R, as this appropriately accounts for the effect of bodyweight on these variables (Banks et al., 2025). Lipidomics data were analyzed by log2-transforming abundances then comparing the abundances between transgenic mice and sex-matched WTs within each tissue using the Limma package in R, and the Benjamini-Hochberg correction was applied to nominal p-values to control for the false discovery rate due to many comparisons. Volcano plots of differentially abundant lipids were generated using the EnhancedVolcano package in R. All data were visualized using ggplot2 in R.

## Results

### PS19 transgenic mice display sex-dependent differences in survival

We employed the previously established PS19 transgenic mouse model (Yoshiyama et al., 2007) to investigate the impact of tauopathy on mouse lifespan. Consistent with this original report, transgenic (Tg) mice displayed dramatically shorter lifespans compared to wild-type (WT) mice (Fig. 1a). Median Tg lifespan was only 51.5% of median WT lifespan (352 days vs 683 days), a statistically significant reduction when analyzed by the logrank test (p<0.0001; Table 1). Visualization of all groups shows a clear separation between the male Tg and female Tg lifespans (Fig. 1b). When sexes were compared, median Tg male lifespan was only 79.8% of the Tg female lifespan (Fig. 1c; 317 days vs 397 days), a statistically significant reduction when analyzed by the logrank test (p<0.0001; Table 1). We did not observe any differences in the median lifespans of WT males compared to WT females (Fig. 1d; 678 vs 703 days).

**Figure 1.**
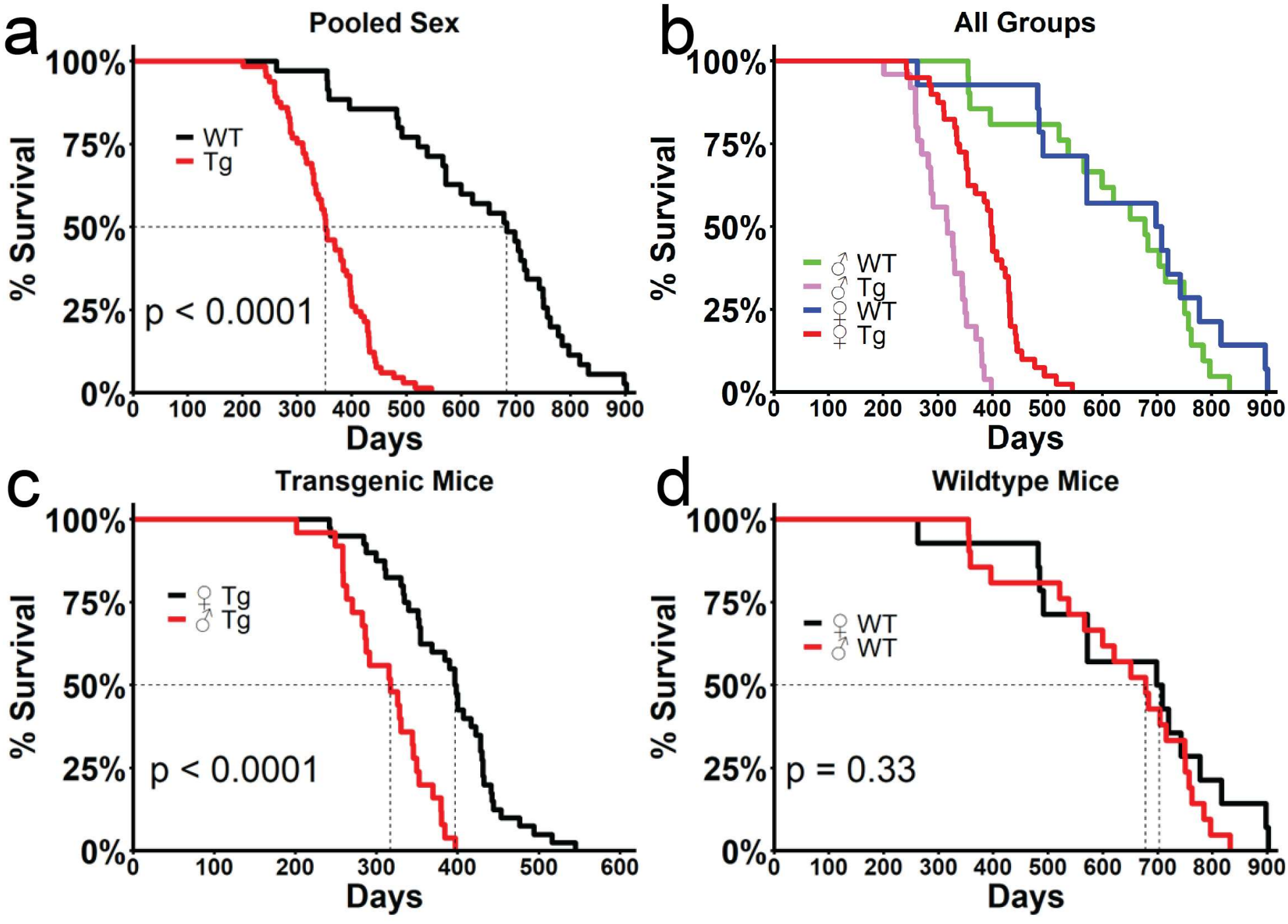
Tauopathy causes sex-dependent differences in survival. Kaplan-Meier survival curves of PS19 transgenic (Tg) and wild-type (WT) mice with sexes pooled (**a**), all groups visualized separately (**b**), Tg males vs. Tg females (**c**) and WT males vs WT females (**d**). P-values presented in the figures were determined by logrank test. Additional statistical analyses of lifespan are presented in Table 1.

**Table 1.** Survival statistics of PS19 transgenic mice and WT controls.

| **Sex** | **Group** | **Median Lifespan** | **% Median Difference** | **Logrank p-value** | **Cox Proportional Hazard** |  | **Maximal Lifespan** |  |
|  |  |  |  |  | **Hazard Ratio** | **p-value** | **75th p-value** | **90th p-value** |
|---|---|---|---|---|---|---|---|---|
| Pooled | WT (n=35) | 683 days | 51.5 | <0.0001 | 1 | <0.0001 | <0.0001 | <0.0001 |
|  | Tg (n=65) | 352 days |  |  | 13.8821 |  |  |  |
| Male Tg (n=25) |  | 317 days | 79.8 | <0.0001 | 1 | <0.0001 | <0.0001 | 0.0377 |
| Female Tg (n=40) |  | 397 days | (Male vs. Female) |  | 0.2165 |  |  |  |
| Male WT (n=21) |  | 678 days | 96.4 | ns | 1 | ns | ns | ns |
| Female WT (n=14) |  | 703 days | (Male vs. Female) |  | 0.7044 |  |  |  |

Cox proportional hazard analysis of Tg mice revealed a significantly greater (p<0.0001) hazard ratio of 13.8821 compared to WT mice (Table 1). When the sexes were analyzed separately, the hazard ratio for female Tg mice was significantly reduced (p<0.0001) to 0.2165 relative to male Tg (Table 1). While the female WT hazard ratio was reduced to 0.7044 relative to the male WTs, this difference was not statistically significant. Survival at the 75^th^ and 90^th^ percentiles of lifespan, evaluated as previously described (Wang et al., 2004), was evaluated to gauge differences in maximal lifespan. Survivorship at both the 75^th^ and 90^th^ percentiles were significantly lower in Tg mice compared to WT mice (p<0.0001 for both, Table 1). Survivorship at the 75^th^ and 90^th^ percentiles were significantly lower in male Tg mice compared to female Tg mice (p<0.0001 and p=0.0377 respectively, Table 1). No differences in maximal survival were observed between male WTs and female WTs (Table 1). Together, these findings indicate that sex dramatically influences the effect of tauopathy on lifespan.

### PS19 transgenic males decline more rapidly than transgenic females

We recorded longitudinal bodyweights in a cohort of Tg mice and WT littermates. We observed a significant main effect of genotype (p=0.0213) on the bodyweight of male Tg mice as well as a highly significant genotype X age interaction (p<0.0001), with post-hoc comparisons revealing significantly lower bodyweights in male Tgs from 6 months of age and onward (Fig. 2a). While the main effect of genotype was statistically insignificant in females, we again detected a highly significant genotype X age interaction effect (p<0.0001) in female Tgs, with post-hoc comparisons again revealing significantly lower bodyweights in Tg females from 6-months on (Fig. 2b). When bodyweight was compared as a percentage to age-and-sex-matched WT controls, we again observed a highly significant genotype X sex interaction effect (p<0.0001) with post-hoc comparisons showing that male Tgs display significantly lower bodyweights (relative to age-and-sex-matched WTs) compared to female Tgs from 9 months of age (Fig. 2c). Analysis of body composition revealed that, like bodyweight, there were no differences in fat or lean mass in young mice (Fig. 2d, e). Similarly, no changes were observed in body fat percent or lean mass percent when these compartments were normalized to total body weight (Supplemental Fig. 1a, b). In both 6-9-month-old male and 7-10-month-old female Tg mice, fat mass was significantly reduced (p<0.05 and p<0.01, respectively) while lean mass was unaffected in both sexes (Fig. 2f, g). Consistent with this, percent body fat mass was significantly reduced and percent lean mass was significantly elevated in both the older Tg males and older Tg females (Supplemental Fig. 1c, d).

**Figure 2.**
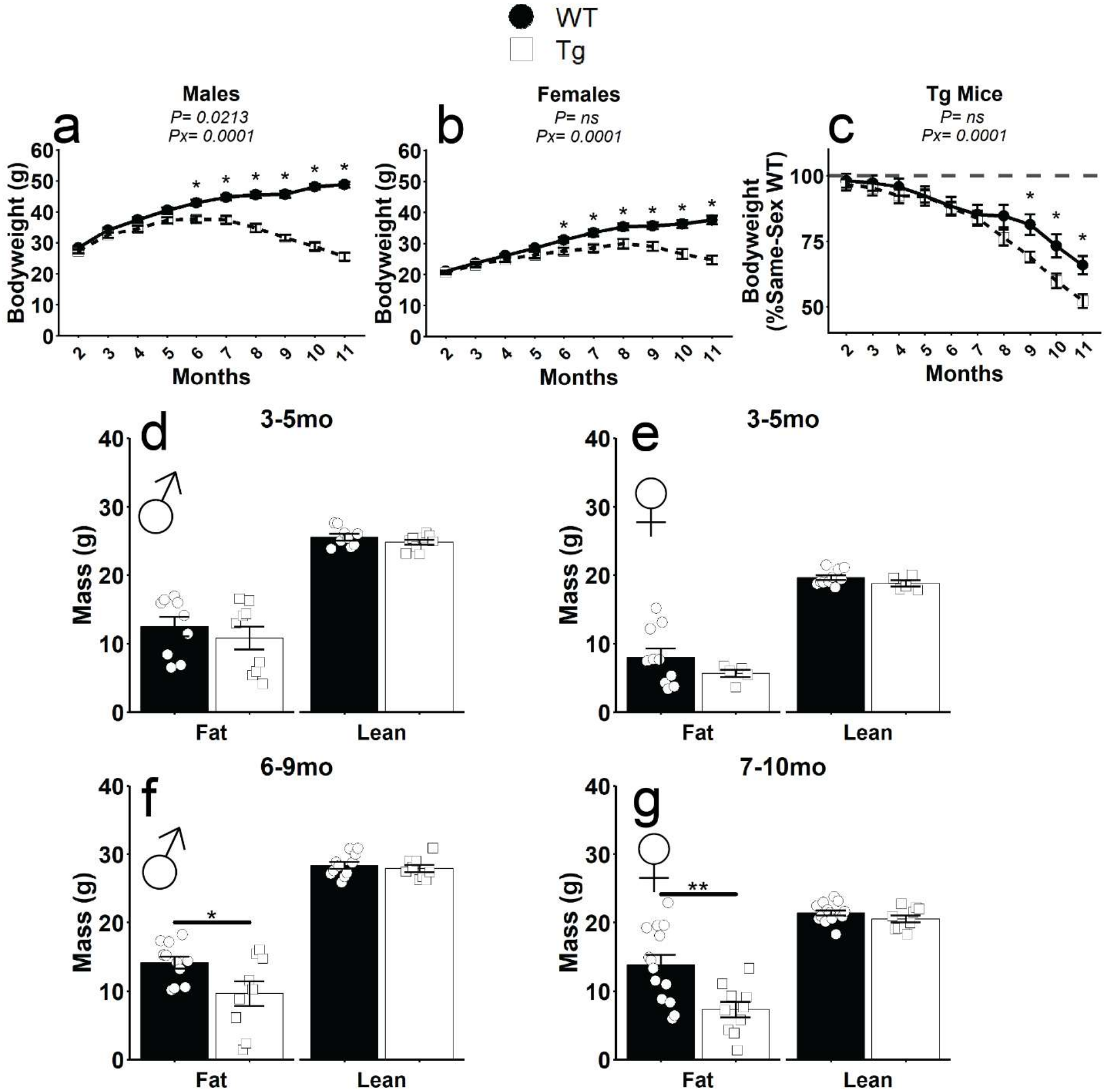
Tauopathy induces physical decline more rapidly in males. Longitudinal male (**a**) or female (**b**) Tg and WT bodyweight. Tg bodyweights represented as a percentage of sex-matched WT control bodyweight (**c**). QMR body composition analysis of body fat mass or lean mass in young males (**d**), young females (**e**), older males (**f**), or older females (**g**). P represents the main effect of genotype, Px represents the interaction of Genotype:Age as determined by linear mixed-effect analysis (**a-c**). *p<0.05 as determined by FDR-adjusted pairwise comparisons (**a-c**). *p<0.05; **p<0.01 as determined by two-tailed t-test (**d-g**). N=32-9 per group (**a-c**); N=9-11 per group (**d, f**); N=5-14 per group (**e, g**).

### Sex influences glucose homeostasis in PS19 transgenic mice

Glucose tolerance tests (GTTs) revealed no effect of genotype on blood glucose in young male Tg mice, and positive area under the curve (pAUC) analysis was comparable in Tg and WT males (Fig. 3a). While the effect of genotype on blood glucose was not significant in young female Tg mice, pAUC was significantly greater in young female Tgs (p<0.05), indicating slower glucose clearance and impaired glucose tolerance in these mice (Fig. 3b). Older male Tg mice did not display any differences in blood glucose or pAUC during GTT (Fig. 3c). While older female Tg mice did not display a significant effect of genotype on blood glucose, fasting blood glucose (minute 0) was markedly reduced in these mice (p<0.0001) and pAUC was significantly (p<0.05) elevated.

**Figure 3.**
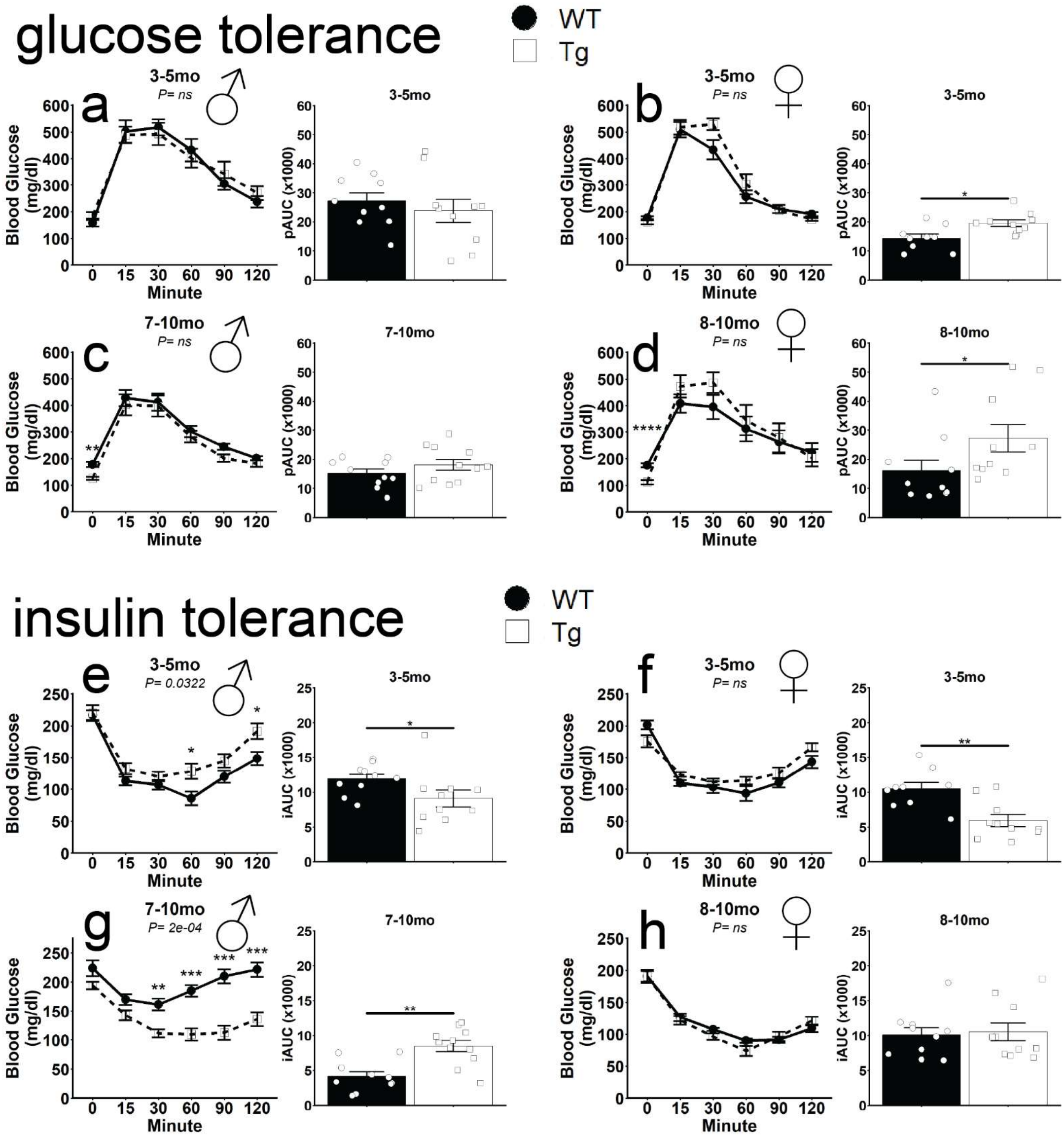
Tauopathy induces male-specific insulin sensitivity. Overnight fasted intraperitoneal glucose tolerance tests in male (**a**, **c**) or female (**b**, **d**) WT and Tg mice at the indicated ages, with positive area under the curve (pAUC) analysis. Ad-lib fed intraperitoneal insulin tolerance tests in male (**e**, **g**) and female (**f**, **h**) WT and Tg mice at the indicated ages, with inverse AUC (iAUC) analysis. P-values represent the main effect of genotype as determined by linear mixed models. *p<0.05; **p<0.01; ***p<0.001 by FDR-adjusted pairwise comparisons, by two-tailed t-test or Mann-Whitney-U test where data were non-parametric (AOC analyses). N=9-11 per group.

Insulin tolerance tests (ITTs) revealed a significant effect of genotype (p=0.0322) on blood glucose in young male Tgs and significantly lower (p<0.05) inverse AUC (iAUC), indicating reduced insulin sensitivity (Fig. 3e). While the effect of genotype on blood glucose was insignificant in Tg females, iAUC was significantly lower (p<0.01) in young female Tgs, again indicating reduced insulin sensitivity (Fig. 3f). ITTs in older males revealed the effect of genotype on blood glucose was highly significant (p=0.0002) and iAUC was significantly elevated (p<0.01) in Tgs, indicating greater insulin sensitivity (Fig. 3g). ITTs in older females revealed no effect of genotype on blood glucose and no differences in iAUC (Fig. 3h). We observed no changes in pAKT-S473/AKT, pAKT-T308/AKT, or pS6-S235/236/S6 ratios in fasted livers of male or female Tg mice (Supplemental Fig. 2a-c). Together, these data indicate that tauopathy disrupts glucose homeostasis during aging differently in males and females.

### PS19 transgenic males have persistently low blood glucose

Ad-lib fed blood glucose levels during the light cycle were significantly lower in male Tg mice, particularly from 11 a.m. onward (fig. 4a). No changes in blood glucose were observed in female Tg mice (fig. 4b). As mice are nocturnal and carry out most of their feeding during the dark cycle, we hypothesized that these reductions in blood glucose were due to a defect in the transgenic mice’s fasting response. We carried out glucagon tolerance testing after an overnight fast to gauge the ability of these mice to produce glucose endogenously. In males, we observed a highly significant effect of genotype (p<0.0001) on blood glucose and a significantly reduced pAUC (p<0.05), with blood glucose being significantly lower at all time points in Tg males (Fig. 4c). While blood glucose at minute 0 was significantly lower in female Tgs, the effect of genotype was not significant and no change in pAUC was observed, and blood glucose was similar at all time points post glucagon challenge (fig. 4d). Relative abundance of *G6pc*, *Pcx*, and *Pygl* (Fig. 4e) as well as *Acacb*, *Cpt2*, and *Ppara* (Fig. 4f) mRNA transcripts were significantly lower (p<0.05) in fasted male Tg livers. Relative abundance of *Pcx, Gcgr* (Fig. 4g) and *Acacb* (Fig. 4h) mRNA transcripts were significantly lower (p<0.05) in fasted female Tg livers. No obvious liver pathology was observed in the livers of these mice; however, male mice displayed significantly lower pCREB/CREB ratios in fasted livers (Supplemental Fig. 3a-c). Together, these data indicate that tauopathy impairs hepatic glucose production and that this effect is more dramatic in males.

**Figure 4.**
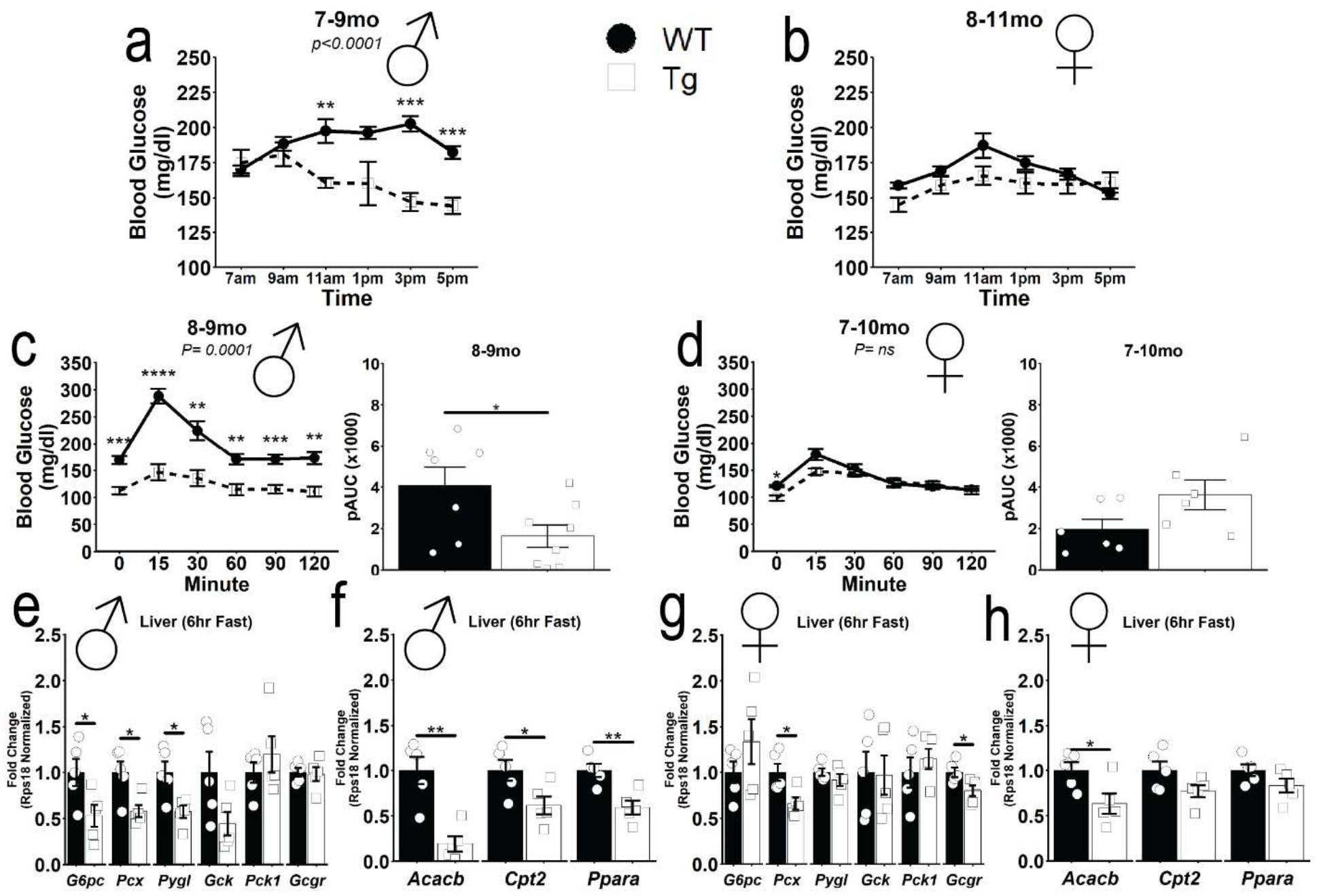
Tauopathy induces male-specific reductions in blood glucose. Ambient blood glucose levels of male (**a**) or female (**b**) WT and Tg mice at the indicated ages. Note that the animal facility maintains a 6am-6pm light cycle. Overnight fasted intraperitoneal glucagon tolerance test in male (**c**) and female (**d**) WT and Tg mice at the indicated ages, with positive area under the curve (pAUC) analysis. Relative transcript abundances, determined by RT-qPCR, in 7-9-month-old livers for glucose production genes (**e**, **g**) or fat metabolism genes (**f**, **h**) in male or female mice as indicated. P-values represent the main effect of genotype, Px represents the interaction of Genotype:Minute as determined by linear mixed models. *p<0.05; **p<0.01; ***p<0.001 by FDR-adjusted pairwise comparisons (**a**-**d**) by two-tailed t-test, or Mann-Whitney-U test where data were non-parametric (**e**-**h** and AUC analyses). N=5-14 per group. *Rps18* was used as an endogenous control for RT-qPCR experiments.

### PS19 transgenic mice have low energy expenditure

24-hour indirect calorimetry revealed a significantly reduced energy expenditure in young male (Fig. 5a), young female (Fig. 5b), older male (Fig. 5c) and older female (Fig. 5d) Tg mice (all p<0.05). After controlling for bodyweight, mean light cycle (p<0.0001) and mean dark cycle (p=0.0050) energy expenditure was significantly lower in young male Tg mice compared to WTs (Fig. 5e). Mean light cycle energy expenditure was significantly lower (p=0.0008) in young female Tg mice after controlling for bodyweight; however, no differences were observed during the dark cycle (Fig. 5f). Mean light cycle energy expenditure was significantly lower (p=0.0004) in older male Tg mice after controlling for bodyweight; however, no differences were observed during the dark cycle (Fig. 5g). Similarly, mean light cycle energy expenditure was significantly lower (p=0.0360) in older female Tg mice after controlling for bodyweight; however, no differences were observed during the dark cycle (Fig. 5h). Together, these indicate that tauopathy reduces energy expenditure and that differences in bodyweight do not account for these observations.

**Figure 5.**
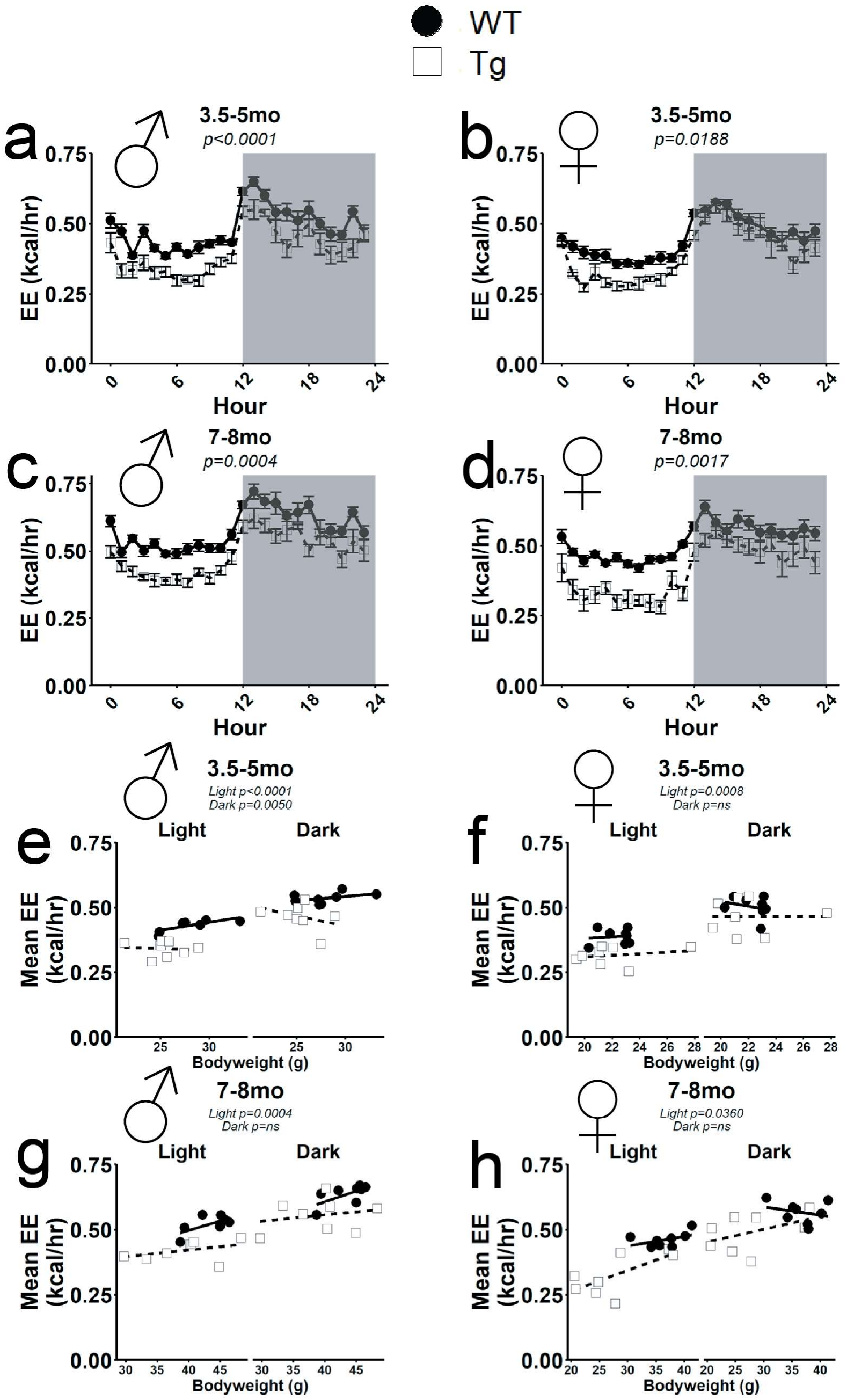
Tauopathy lowers organismal energy expenditure. Energy expenditure (EE) observed during 24-hour indirect calorimetry in male (**a, c**) or female (**b, d**) WT and Tg mice at the indicated ages. Mean energy expenditure, analyzed with bodyweight as a covariate, in male (**e, g**) and female (**f, h**) WT and Tg mice at the indicated ages. P-values in **a-d** represent the main effect of genotype as determined by linear mixed models. P-values in **e-h** represent the main effect of genotype for light or dark cycles, after controlling for bodyweight, determined by ANCOVA. N=8 per group.

### Glucose and fat oxidation in PS19 transgenic mice

24-hour indirect calorimetry revealed that respiratory exchange ratio (RER) was comparable in Tg mice compared to age and sex-matched WTs (Supplemental Fig. 4a-d), although a trend (p<0.1) toward lower RER was observed in female Tg mice particularly during the dark cycle (Supplemental Fig. 4b). To more completely understand how whole-body metabolism was affected in these mice, we calculated rates of glucose oxidation and fat oxidation during the calorimetry session. Mean light cycle glucose oxidation was significantly lower (p=0.0400) in young male Tg mice after controlling for the effect of bodyweight (Supplemental Fig. 4e). No changes in mean glucose oxidation were observed in young female Tg mice (Supplemental Fig. 4f) or in older male Tg mice (Supplemental Fig. 4g). Mean light cycle glucose oxidation rate was significantly lower (p=0.0010) in older female Tg mice (Supplemental Fig. 4h). Mean fat oxidation rate was not different in any group evaluated (Supplemental Fig. 5).

### PS19 transgenic mice display sex-dependent differences in the circulating and central lipidome

Targeted lipidomic analyses quantified 160 different lipids in the serum and 254 different lipids in the brain tissues (cerebellum, cortex, or whole brain). In the serum of 7-9-month-old mice, we detected 47 differently abundant lipids in male Tg mice compared to male WT mice (Fig. 6a; Supplemental Table S1) but 0 differently abundant lipids in females (Fig. 6b; Supplemental Table S2). Among the 47 differently abundant lipids identified in male Tg serum, 13 were phosphatidylcholines (PC), 8 were ceramides (Cer), 8 were sphingomyelins (SM), 6 were triacylglycerols (TG), 5 were hexosylceramides (HexCer), 2 were cholesterol esters (CE), 2 were diacylglycerols (DG), 1 was a dihydroceramide (DHCer), 1 was a phytoceramide (PhytoCer), and 1 was a ganglioside (GM3; Supplemental Table S1). All of these were reduced in abundance. In the cerebellum of 9-14-month-old mice, we detected 41 differently abundant lipids in male Tg mice compared to WT mice (Fig. 6c; Supplemental Table S3) but again 0 differently abundant lipids in females (Fig. 6d; Supplemental Table S4). Among the 41 differently abundant lipids identified in male cerebellum, 37 were TG, 3 were Alkyldiacylglycerols (TG-O), and the single upregulated lipid was a DG (Supplemental Table S3). In the cortex of 9-14-month-old mice, we detected 6 differently abundant lipids in male Tg mice compared to WT mice (Fig. 6e; Supplemental Table S5) and 16 differently abundant lipids in female Tg mice compared to WT mice (Fig. 6f; Supplemental Table S6). Among the 6 differently abundant lipids identified in male cortex, 3 were TG, 1 was Cer, 1 was PC, and 1 was DG (Supplemental Table S5). Among the 16 differently abundant lipids identified in female cortex, 14 were TG, 1 was 1-deoxyceramide, and 1 was PC (Supplemental Table S6). We did not detect any differently abundant lipids in whole-brain tissue from 7–9-month-old mice (Fig. 6g-h; Supplemental Table S7-S8). This observation is consistent with region-specific changes existing which may be obscured when whole-brain homogenates are used. Together, these demonstrate that tauopathy dramatically influences the lipidome in circulation and in the brain in a sex-specific manner.

**Figure 6.**
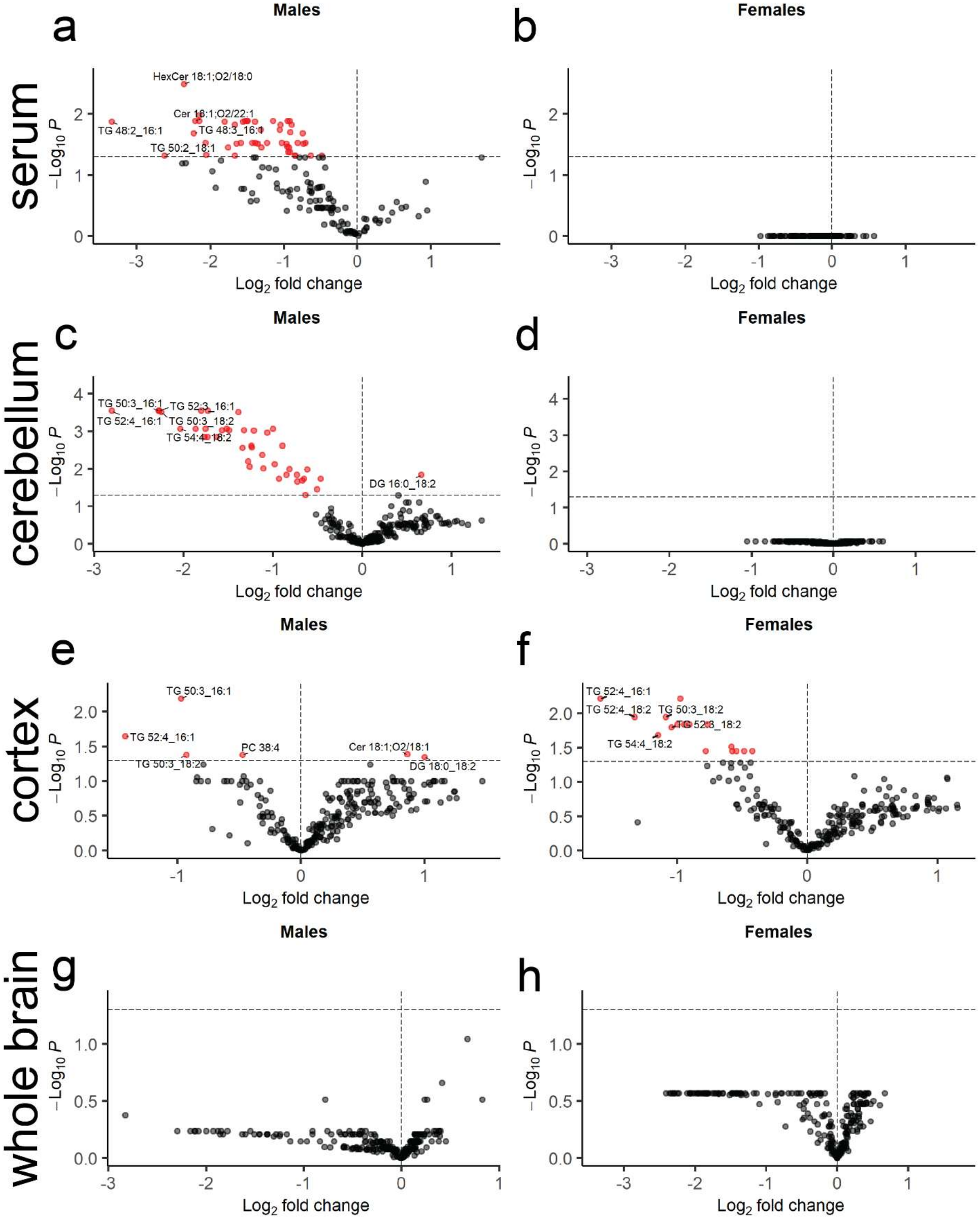
Tauopathy affects circulating and central lipidome. Volcano plots of differently abundant serum lipids in 7–9-month-old male (**a**) or female (**b**) Tg mice relative to sex-matched WTs. Differently abundant cerebellum lipids in 9–14-month-old male (**c**) or female (**d**) Tg mice relative to sex-matched WTs. Differently abundant cortex lipids in 9–14-month-old male (**e**) or female (**f**) Tg mice relative to sex-matched WTs. Differently abundant whole brain lipids in 7–9-month-old male (**g**) or female (**h**) Tg mice relative to sex-matched WTs. Data presented as points representing individual lipids. P-values were FDR-adjusted before being -Log_10_ transformed for visualization. N=5-6 per group.

## Discussion

Our data highlight the importance of considering sex in mouse models of tauopathy and neurodegenerative disorders. Here, we show that male P301S Tg mice have shorter lifespans compared to female Tg mice, and that these male Tg mice display more rapid declines in body weight compared to female Tgs. Glucose tolerance was unaffected in male Tg mice but impaired in female Tg mice. Although insulin sensitivity was reduced in young Tg mice of both sexes, older male Tg mice exhibited a greater glucose-lowering response during insulin tolerance testing. Older male Tgs also displayed remarkably lower fasting blood glucose levels compared to WT controls and significantly lower abundance of mRNA transcripts necessary for hepatic glucose production, features which were markedly less apparent in female Tgs. Male and female Tg mice were generally similar in that they both had lower energy expenditure and relied less on glucose oxidation to meet energy requirements; however, they differed dramatically in their lipidomic profiles. Male Tgs displayed significantly more differently abundant lipids in the serum and cerebellum while female Tgs displayed more differently abundant lipids in the cortex. Together, our data indicate that sex dramatically alters how expression of pathogenic tau impacts the aging process as well as whole-organism physiology.

The present work builds upon our understanding of how sex influences survival in the context of tauopathy. The initial publication detailing the PS19 transgenic mice clearly demonstrates that these transgenic mice are short-lived (Yoshiyama et al., 2007), but left sex-specific effects unexplored. Our survival analysis revealed that male Tg mice displayed a median lifespan that was only 79.8% of the median lifespan of female Tg mice as well as significant reductions in the survival at the 75^th^ and 90^th^ percentiles of lifespan compared to female Tgs. The changes in both median and maximal lifespan provide evidence that the aging process is slowed in females within the context of this model (Austad et al., 2026; Moorad et al., 2012). Our survival data are consistent with a previous report of reduced survival in male P301S mice; however, this work was limited to an approximately 12-month observation period making assessment of maximal survival impossible (Sun et al., 2020). In a similar P301L transgenic tau mouse model, sex-dependent effects opposite to our observations were reported with P301L males significantly outliving P301L females, although it should be noted that all wild-type controls were reported dead before 600 days, suggesting that husbandry conditions may have been sub-optimal in this case (Buccarello et al., 2017). Together, these data may indicate that the specific tau mutation may interact with sex to affect survival. Similar effects have been reported in the context of Alzheimer’s disease models, with male APP/PS1 double transgenic mice displaying improved median survival over female APP/PS1 mice and female 3xTg-AD mice displaying improved median survival over male 3xTg-AD mice (Kane et al., 2018; Roberts et al., 2025).

Our observation that bodyweight decline was more pronounced in the short-lived male Tg mice relative to the female Tg mice is consistent with an “obesity paradox” where greater body mass index is a risk factor for the development of dementia but also predicts lower mortality in patients with dementia (Chang et al., 2026; Son et al., 2026; Zhang et al., 2024). This decline in bodyweight among PS19 males and the coincident reduction in lifespan have been reported by others as well (Sun et al., 2020). While the obesity paradox is controversial and is not universally observed, maintenance of late-life bodyweight in mice has been associated with extended lifespan and thus may represent an organismal resilience during aging or age-associated diseases like dementia (Di Francesco et al., 2024; Simati et al., 2023).

The more pronounced decreases in blood glucose following an insulin tolerance test, typically interpreted as improved insulin sensitivity, may reflect an impairment in endogenous glucose production in these Tg mice (Virtue & Vidal-Puig, 2021). Lower blood glucose following an insulin challenge can also represent impairments in compensatory blood glucose-elevating mechanisms, which would be supported by the persistently low blood glucose, glucagon insensitivity, and reduced abundance of hepatic glucose production mRNAs observed in our Tg males. Severe hypoglycemia has been shown to induce tau hyperphosphorylation and persistent hypoglycemia has previously been demonstrated to worsen cognitive decline and pathology in diabetic APP/PS1 mice (He et al., 2022; Planel et al., 2004). Spatial transcriptomic analysis within the brain of P301S mice has indicated that elevation of mRNAs involved in glycolysis, particularly *Pgk1*, precedes tau pathology (Wang et al., 2026). This may begin to provide a mechanism for the accelerated mortality in our male Tg mice, as the impaired hepatic glucose production we observed could cause a failure to meet the glucose demand imposed by early induction of glycolysis genes. That *Pgk1* is an X-linked gene is particularly interesting, and future work examining how biological sex impacts glucose metabolism in tauopathy is warranted to more completely understand the progression of these diseases.

We observed marked differences in the lipidome of male and female Tg mice, with striking heterogeneity across tissues. In the serum, male Tg mice exhibited widespread reductions in circulating lipids, including ceramides, sphingomyelins, hexosylceramides, and triglycerides, whereas no significant alterations were detected in females. These findings are particularly interesting given previous reports associating circulating sphingolipids with AD risk. Notably, Mielke and colleagues (2017) demonstrated that associations between circulating ceramides, sphingomyelins, and AD risk differ by sex, suggesting that sex may influence the relationship between peripheral lipid metabolism and neurodegenerative disease. Within the brain, lipidomic alterations were predominantly observed in the cerebellum of male Tg mice and cortex of female Tg mice, with triglycerides (TGs) comprising most of the significantly altered species. Recent work in the P301S transgenic mouse model identified a pattern (although not statistically significant) of reduced TGs in the cortex of female Tg mice (Maroto-Juanes et al., 2026). While males were not evaluated in their work, our observation that TGs were the most prominently downregulated lipid class in our comparatively longer lived female Tg mice may implicate TG metabolism in the progression of tau pathology. In the context of AD, lower TG abundance has been associated with resistance to cognitive decline (van der Vliet et al., 2026). These findings may suggest that lower TG abundance contributes to the reduced mortality observed in female Tg mice; however, more research to establish causation is obviously necessary. The regional heterogeneity observed in our study is consistent with previous lipidomic investigations demonstrating distinct lipid alterations across brain regions in AD mouse models (Ferré-González et al., 2024; Zhao et al., 2026). Interestingly, we detected no significant lipidomic alterations in whole-brain homogenates, in contrast to past work in this mouse model which found marked elevation in several ceramides when whole brain hemispheres were evaluated (Tallon et al., 2023). This may be a result of pooling sexes, as Tallon and colleagues pooled both males and females in their lipidomic analysis. Together, these findings suggest that tauopathy is associated with sex- and tissue-dependent alterations in lipid homeostasis.

While our study establishes biological sex as a primary regulator of systemic decline in tauopathy, several limitations warrant future investigation. First, the precise neuro-circuits or neuroendocrine signals connecting central P301S tau accumulation to peripheral hepatic CREB dephosphorylation remain to be identified. Second, whether gonadectomy or sex hormone supplementation can reverse the hepatic gluconeogenic defect in male Tg mice requires formal testing. Future studies exploring sex-specific metabolic interventions—such as targeted gluconeogenic support or tissue-specific lipid therapies—may offer novel therapeutic avenues beyond traditional CNS-directed approaches.

In summary, we demonstrate that P301S transgenic mice are significantly short-lived compared to WT mice, and male Tg mice are significantly short-lived compared to the female Tg mice. Male Tg mice also display more dramatic losses in bodyweight and have an impaired ability to endogenously produce glucose during a fast. Both male and female Tg mice have significantly lower whole-body energy expenditure compared to WTs. Lipidomic analysis of serum and the cerebellum identified reductions of 47 and 41 lipids, respectively, in male Tg mice (along with elevation of a single lipid in male Tg cerebellum) while no differences were observed in females. Lipidomic analysis of cortex tissue revealed notable differences between the sexes, with male Tg mice exhibiting reduced abundance of four lipids and increased abundance of two lipids while female Tg mice displayed 16 lower lipids. Together, these findings demonstrate that the physiological consequences of tauopathy differ substantially between males and females and highlight the importance of considering biological sex when investigating disease progression.

## Author Contributions

LYS and SAS conceived the study, secured funding, and managed overall direction. LYS, SAS, and ATL designed experiments. ATL, KL, PS, and LW collected data. ATL and LW analyzed data. ATL took the lead in writing the manuscript. All authors contributed edits and provided critical feedback that helped shape the final manuscript.

## Acknowledgements

We would like to thank the laboratory of Dr. Thane Wibbels for technical support with histological analysis. The authors would like to recognize the critical feedback and insightful comments from all members of the Sun Lab that helped conceive this manuscript.

---

**Supplemental Figure 1.**
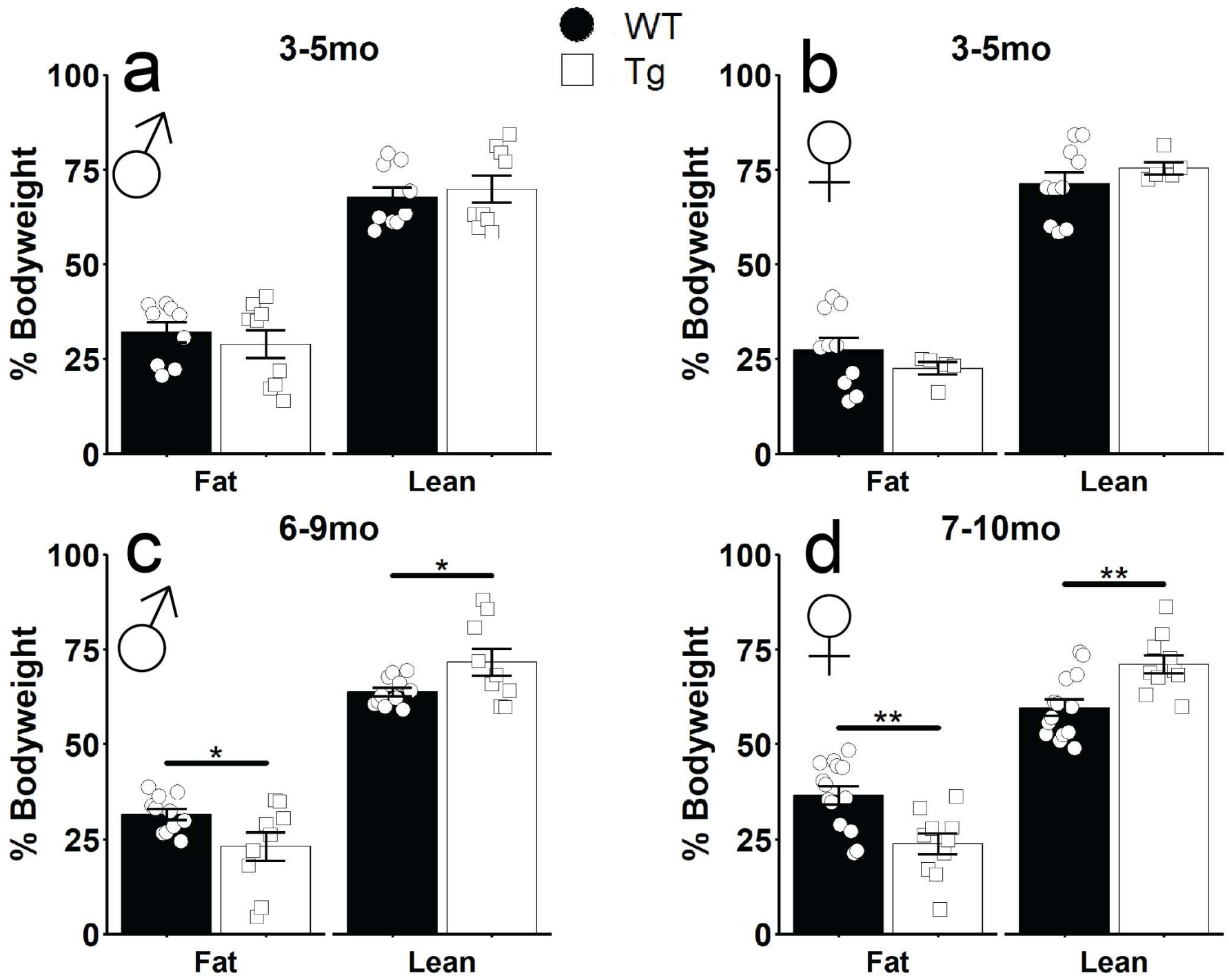
QMR body composition analysis of body fat or lean mass as a percentage of total body weight in young males (**a**), young females (**b**), older males (**c**), or older females (**d**). *p<0.05; **p<0.01 as determined by two-tailed t-test. N=9-11 per group (**a, c**); N=5-14 per group (**b, d**).

**Supplemental Figure 2.**
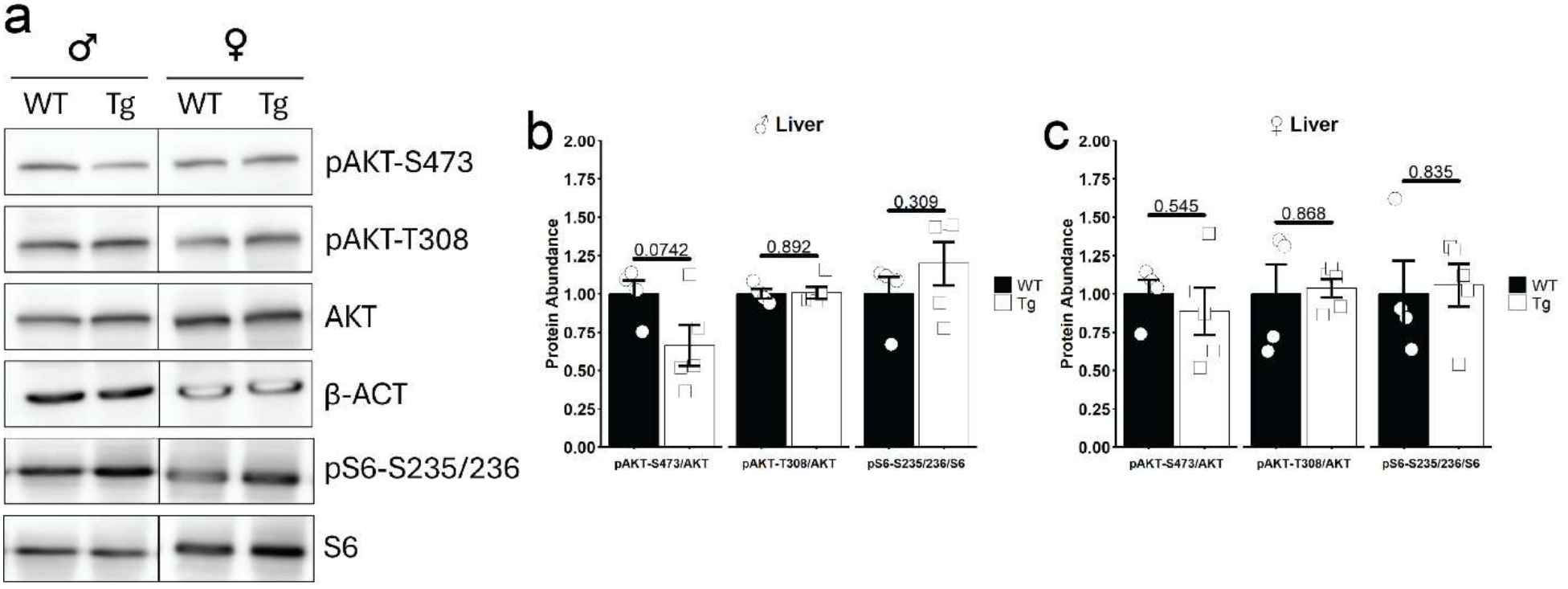
Representative liver western blots of classical insulin sensitivity markers in 7-9-month-old mice after a 5 hour fast (**a**). Quantification of phosphorylated protein to total protein ratios in male (**b**) or female (**c**) mice. P-values determined by two-tailed t-test. N=4-5 per group.

**Supplemental Figure 3.**
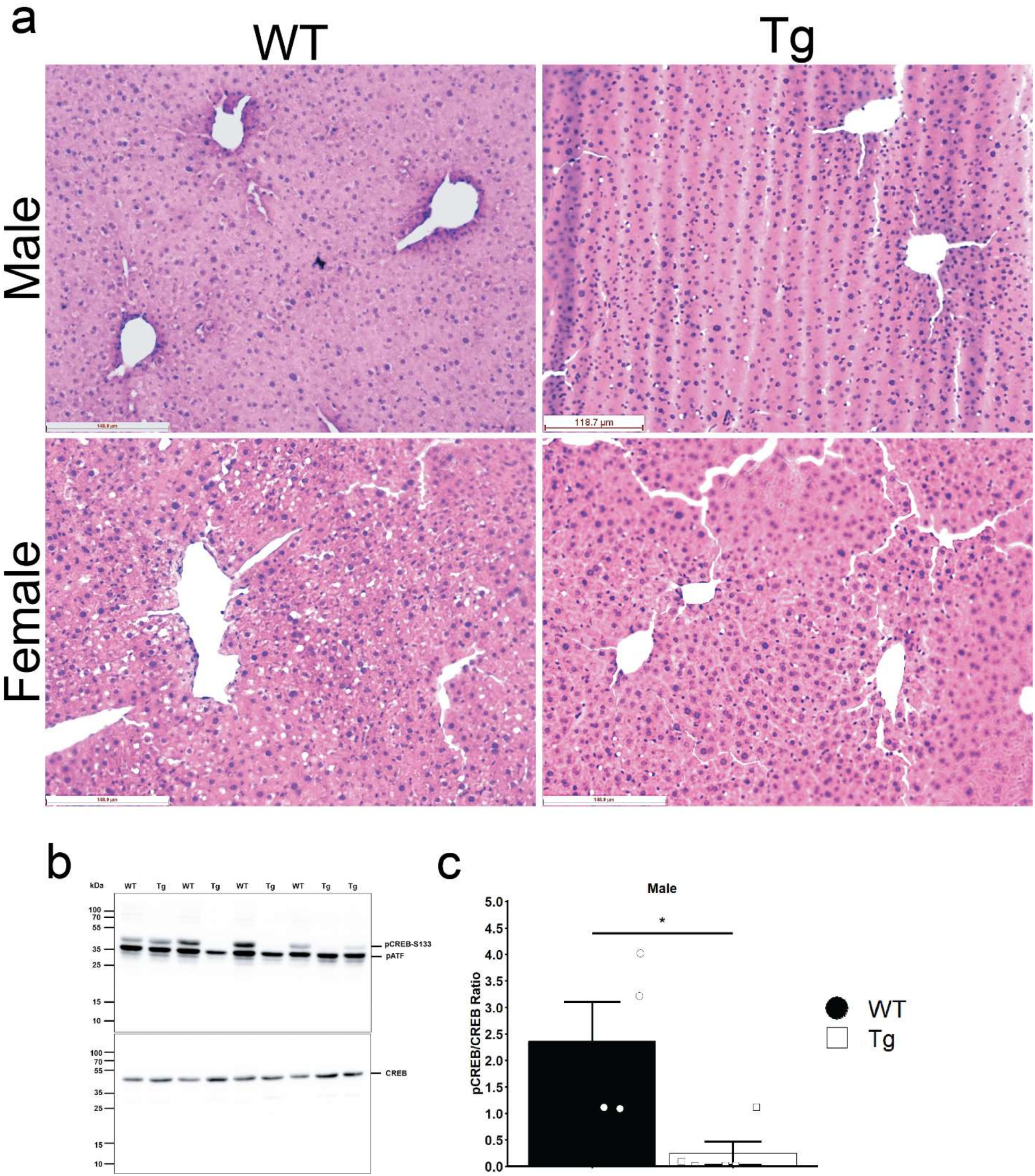
Representative hematoxylin and eosin staining in 7-9-month-old livers (**a**). Western blot of pCREB-S133 and total CREB in livers of 7-9-month-old males following a 5-hour fast (**b**). Quantification of pCREB-S133/CREB ratio (**c**). *p<0.05 determined by two-tailed t-test. N=4-5 per group. Scale bars are provided. It should be noted that the pCREB antibody also detects phosphorylated-ATF, which has a lower molecular weight than pCREB.

**Supplemental Figure 4.**
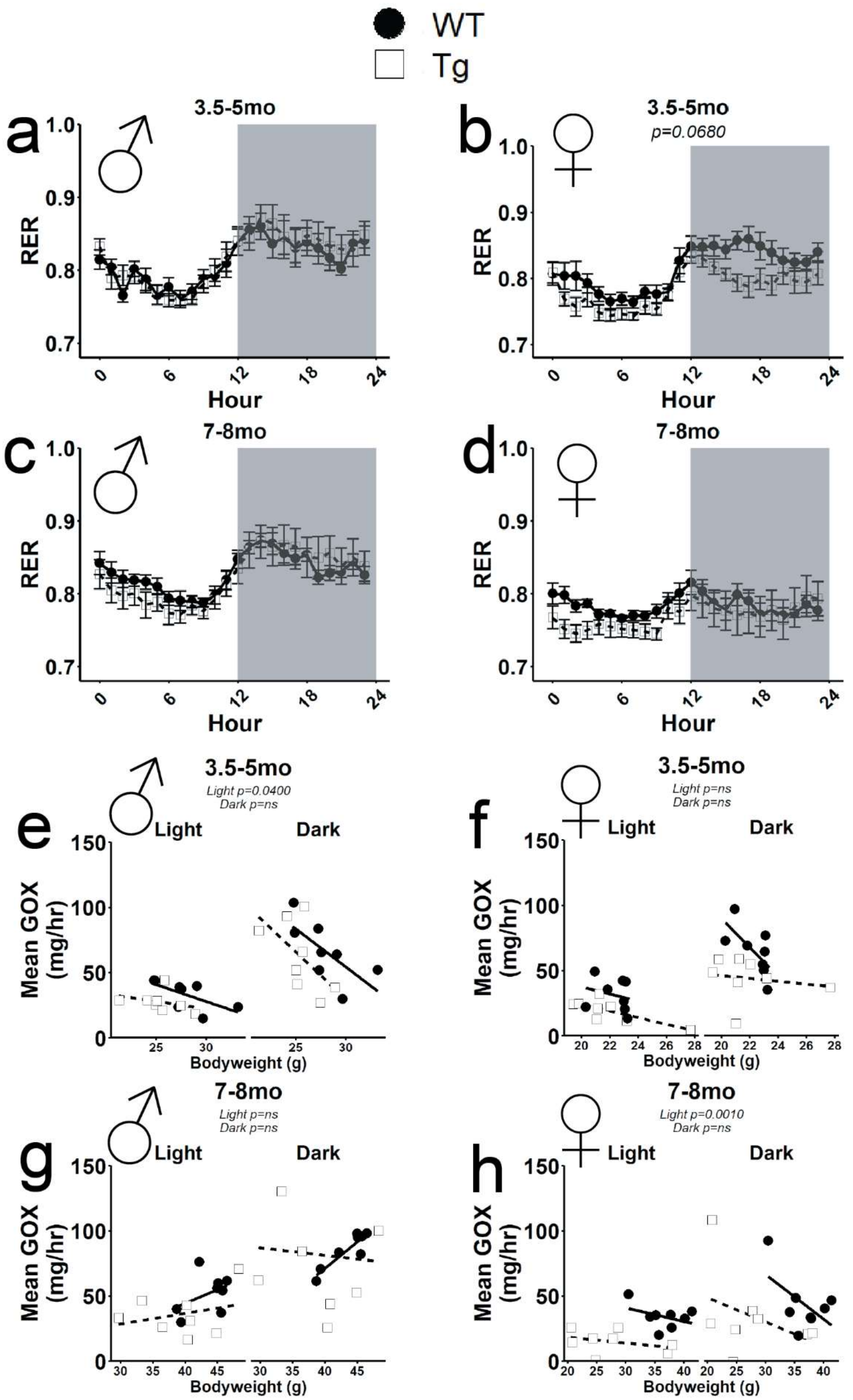
Tauopathy affects peripheral glucose metabolism. RER observed during 24-hour indirect calorimetry in male (**a**, **c**) or female (**b**, **d**) WT and Tg mice at the indicated ages. Mean glucose oxidation (GOX), analyzed with bodyweight as a covariate, in male (**e**, **g**) and female (**f**, **h**) WT and Tg mice at the indicated ages. P-values in **a**-**d** represent the main effect of genotype as determined by linear mixed models. P-values in **e**-**h** represent the main effect of genotype for light or dark cycles, after controlling for bodyweight, determined by ANCOVA. N=8 per group.

**Supplemental Figure 5.**
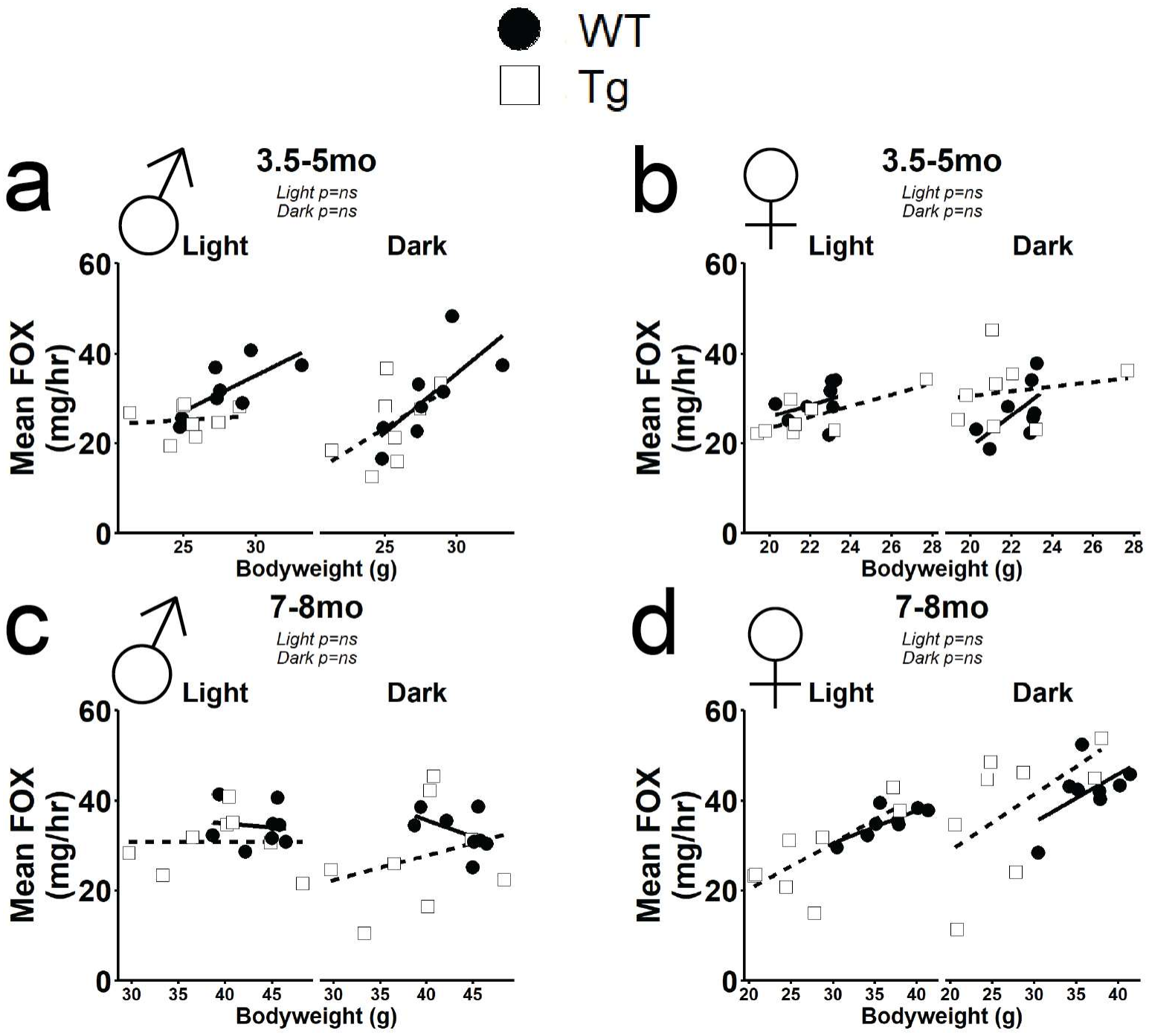
Tauopathy does not affect whole body fat oxidation. Mean fat oxidation (FOX), analyzed with bodyweight as a covariate, in male (**a**, **b**) and female (**c**, **d**) WT and Tg mice at the indicated ages. P-values in **a**-**d** represent the main effect of genotype as determined by linear mixed models. P-values represent the main effect of genotype for light or dark cycles, after controlling for bodyweight, determined by ANCOVA. N=8 per group.

